# Whole-body deletion of GPR19 in mice leads to sex-dependent changes in cardiac structure and function under obesogenic conditions

**DOI:** 10.64898/2026.12.29.777406

**Authors:** Bellina A.S. Mushala, Nisha Bhattarai, Michael W. Stoner, Paramesha Bugga, Janet R. Manning, Maryam Sharifi-Sanjani, Amber Vandevender, Scott Hahn, Adam Straub, Michael J. Jurczak, Iain Scott

**Affiliations:** Vascular Medicine Institute, University of Pittsburgh, Pittsburgh, PA, USA; Division of Cardiology, Department of Medicine, University of Pittsburgh, Pittsburgh, PA, USA; Division of Endocrinology and Metabolism, Department of Medicine, University of Pittsburgh, Pittsburgh, PA, USA; Department of Pharmacology and Chemical Biology, University of Pittsburgh, Pittsburgh, PA, USA

**Keywords:** Heart, GPR19, High Fat Diet, Glucose, Obesity

## Abstract

Physiological processes are regulated by multiple systems, many of which are further modulated in response to biological sex. This is particularly true of whole-body energy metabolism, the control of which varies greatly between males and females, partly in response to different sex hormones. In previous work we demonstrated that male and female mice lacking whole-body expression of the orphan G-protein coupled receptor, GPR19, had a differential response to a short-term high fat diet (HFD) in the liver. In the current manuscript, we examined how a long-term HFD impacted cardiac metabolism and function in wildtype and whole-body GPR19 knockout (KO) mice. We show that female GPR19 KO mice develop increased insulin resistance after 24 weeks of HFD, while male GPR19 KO animals show no difference from wildtype mice. Hearts from female mice showed changes in fatty acid and glucose metabolism enzyme abundance, however neither sex displayed changes in cardiac fatty acid or glucose oxidation rates. Finally, we found that male GPR19 KO mice on a HFD displayed reduced cardiac output and coronary flow, which was unrelated to changes in cardiac vasoreactivity. We conclude that loss of GPR19 affects male and female mouse hearts differently in terms of cardiac function.

## INTRODUCTION

As the largest family of membrane proteins, G-protein coupled receptors (GPCRs) transduce extracellular signals to intracellular responses, and mediate multiple physiological functions including vision, olfaction, behavior, neurotransmission, immunity, and metabolic homeostasis. Consequently, loss of GPCR function is implicated in many diseases (Lander et al., 2001, Pierce et al., 2002, Rosenbaum et al., 2009, Katritch et al., 2013). There are over 800 GPCRs encoded by the human genome, which are categorized into five classes - Glutamate, Rhodopsin, Adhesion, Frizzled/Taste2, and Secretin - based on their sequence and structural similarity (Fredriksson et al., 2003, Takeda et al., 2002). The class A Rhodopsin-like receptors are the largest, most diverse, and well-studied GPCR group, containing more than 75% of the identified receptors (Fredriksson et al., 2003). Despite their ubiquitous expression and physiological significance, more than 140 GPCRs have undetermined endogenous ligands and/or biological functions and are thus termed “orphan GPCRs” (Levoye et al., 2006, Tang et al., 2012).

G-coupled protein receptor 19 (GPR19) is a class A orphan GPCR that was first identified from a human genome expressed sequence tag (EST) database (O’Dowd et al.,1996), with abundant expression observed in the brain during mouse embryogenesis (Hoffmeister-Ullerich et al., 2004). A recent report further demonstrated that GPR19 is expressed in the suprachiasmatic nucleus of the adult hypothalamus and may be involved in the regulation of circadian rhythms (Yamaguchi et al., 2021). In addition to the brain, GPR19 is differentially expressed in several peripheral tissues, including the heart, liver, and kidney (Hoffmeister-Ullerich et al., 2004, Regard et al., 2008). The Gpr19 gene contains an intronless open reading frame spanning 1245 nucleotides that was mapped to human chromosome 12 (p13.2–12.3), while in mice it resides on chromosome 6G1 with a transcript size of 1.6kb (O’Dowd et al.,1996, Hoffmeister-Ullerich et al., 2004). Its nucleotide sequence exhibits 85% homology to the human receptor and 93.5% to rat GPR19, encoding a 415 amino acid protein with a 47.7kDA molecular mass (O’Dowd et al.,1996, Hoffmeister-Ullerich et al., 2004).

Several studies suggest that GPR19 mediates adropin signal transduction in different tissues (Stein et al., 2016, Rao and Herr 2017, Thapa et al., 2018). Our lab was the first to show that adropin signals through GPR19 in cardiac cells to trigger downstream signaling cascades that regulate mitochondrial fuel metabolism, however a clear description of this biological pathway *in vivo* remains to be elucidated (Thapa et al., 2018). Data from the Tabula Muris scRNA-seq database reveals GPR19 expression in mice is observed in various cardiovascular cell populations, including cardiomyocytes, endothelial cells, and fibroblasts **(Figure 1) –** all cardiac cellular populations known to respond to adropin (Sato et al., 2018, Lovren et al., 2010). While the potential therapeutic effects of adropin have been studied in animal models of obesity-related diseases, the tissue-specific regulation of its signaling pathways via cell membrane receptors has yet to be firmly established *in vivo*. In this report, we characterized the metabolic phenotype of both lean and diet-induced obese wildtype and novel GPR19 knockout (KO) mice by examining whole-body and cardiac-specific effects. Our results suggest that GPR19 deficiency impairs whole-body metabolism, subsequently leading to sex-dependent cardiac dysfunction that resembles the early stages of diabetic cardiomyopathy. Therefore, GPR19 may serve a potential physiological role in the regulation of metabolic homeostasis.

**Figure 1:**
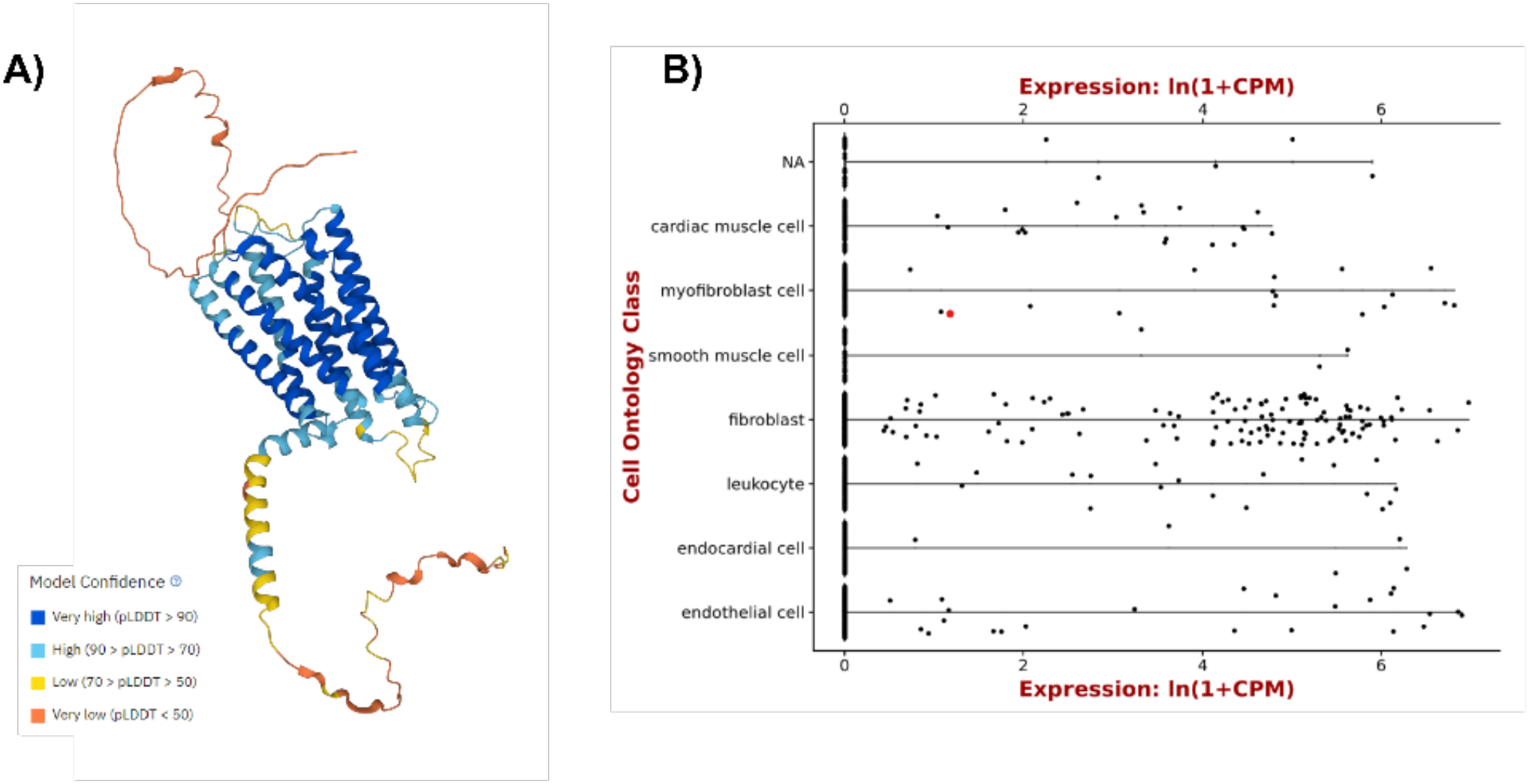
GPR19 Structure and Expression in the Heart. (A) Structure prediction of human GPR19 (Q15760) from AlphafoldDB. (B) Data from Tabula Muris sc-RNAseq database shows expression of GPR19 across several different cardiac cell populations.

## METHODS

### Animal Care and Use

*Gpr19* heterozygous *(Gpr19*^+/−^) mice (Mushala et al., 2023) were obtained from the Mutant Mouse Resource & Research Centers (MMRRC strain name, C57BL/6N-*A^tm1Brd^* Gpr19*^tm1b(KOMP)Mbp^*/JMmucd) (RRID:MMRRC 047948-UCD). Whole-body *Gpr19* null (*Gpr19*^−/−^; KO) mice and wildtype (WT) controls were bred from heterozygote mutant crosses. Animals were housed in the University of Pittsburgh animal facility under standard conditions with *ad libitum* access to water and food and maintained on a constant 12 h light (ZT 0–12)/12 h dark (ZT 12–24) cycle. Male and female GPR19 WT and KO animals were fed a low-fat chow diet (chow; 60% carbohydrate, 26% protein, 14% fat; ProLab IsoPro RMH 3000) from birth to 10-13 weeks of age, then switched to a high fat diet (HFD; 20% carbohydrate, 20% protein, 60% fat; Research Diets D12492) for 24 to 26 weeks to assess *ex vivo* and *in vivo* cardiac function under chronic obese conditions. Control (chow) mice remained on the low-fat diet for the same time frame. Animals were euthanized by CO_2_ asphyxiation/cervical dislocation, and cardiac tissue was excised to be flash frozen in liquid nitrogen after drawing blood from the right ventricle (RV) that was spun at 10,000 rpm for 1 minute to obtain plasma for analysis. Experiments were conducted in compliance with National Institutes of Health guidelines and followed procedures approved by the University of Pittsburgh Institutional Animal Care and Use Committee.

### Echocardiography

Mice were anesthetized using isofluorane (1.5%–2.0% v/v by inhalation) and monitored for cardiac functional parameters in the supine position using a Visual Sonics Vevo 3100. Core temperature was maintained at 37 °C by imaging mice while on a heating pad, and heart rates were kept consistent between experimental groups (∼400–500 beats per min). Short axis M-mode was used to assess LV dimensions and motion patterns, pulsed-wave (PW) doppler mode to evaluate blood flow velocities across the mitral valve, and tissue doppler mode to measure mitral annular plane velocity. Doppler profiles were acquired in the parasternal long axis (PLAX) apical 4 chamber view. Left atrial area was quantified in the apical 4-chamber view by tracing the border of the left atrium. Markers of systolic and diastolic function were calculated using standard echocardiography equations. At the end of the procedure, all mice recovered from anesthesia without difficulties. Image analysis was performed independently by a blinded sonographer and all parameters were measured at least 3 times, and averages are presented.

### Intraperitoneal Glucose Tolerance Test (IPGTT)

Glucose tolerance tests (GTTs) were performed as previously described (Jurczak et al., 2011) with minor modifications. After an overnight fast (∼16 h), mice were set-up in restrainers with tails snipped < 5mm to prime for blood collection and left to acclimate under a heated bulb for 2 h. Basal plasma samples (t = 0) were collected, then mice were injected intraperitoneally with a 1-2 g/kg glucose bolus. Blood glucose was measured by tail bleed at set time points using a Bayer Contour Next EZ handheld glucometer (t = 15, 30, 45, 60, and 120 min). The study concluded after 2 h at ZT 8. Insulin levels in plasma were measured using the STELLUX Chemiluminescent Rodent Insulin ELISA kit (ALPCO Diagnostics).

### Isolated Working Heart Perfusions

*Ex vivo* cardiac function and substrate metabolism/use/utilization was measured using a Harvard Apparatus ISHR isolated working heart system as previously described with minor modifications (Manning *et al.,* 2019, Bakrania *et al*., 2016). Hearts from anesthetized mice were rapidly excised and cannulated via the aorta in warm oxygenated Krebs-Henseleit buffer (118 mM NaCl, 25 mM NaHCO_3_, 0.5 mM Na-EDTA [disodium salt dihydrate], 5 mM KCl, 1.2 mM KH_2_PO_4_, 1.2 mM MgSO_4_, 2.5 mM CaCl_2_, 11 mM glucose). Retrograde (i.e., Langendorff) perfusion was initiated to blanch the heart, maintained at a constant aortic pressure of 50 mmHg with a peristaltic pump through a Starling resistor. A small incision was next made in the pulmonary artery to allow perfusate to drain, and the heart was paced at a rate slightly above the endogenous rate (∼360–500 bpm). The left atrium was then cannulated via the pulmonary vein, and anterograde perfusion was initiated with a constant atrial pressure of 11 mmHg against an aortic workload of 50 mmHg. Left ventricle pressure was measured via Mikro-tip pressure catheter (Millar) carefully inserted into the LV through the aorta. The work-performing heart was perfused with Krebs-Henseleit buffer supplied with trace amounts of radiolabeled [U-^14^C] glucose and [9, 10-^3^H] oleic acid to assess rates of substrate metabolism. The perfusate was continuously oxygenated with a gas mixture of 95% O_2_ and 5% CO_2_. The heart was sealed in the water-jacketed chamber and permitted to equilibrate for 15 min while performing work to establish baseline functional parameters. After equilibration, aortic and atrial pressure, left ventricular pressure, cardiac output, and aortic flow were directly measured for ∼7 min. Cardiac effluent was then collected in duplicate to record coronary flow rate and quantitatively recover ^14^CO_2_ and ^3^H_2_O byproducts to determine the metabolic rates of glucose and fatty acid oxidation. Mouse hearts that failed to equilibrate and/or function after cannulation were excluded from the working heart analysis.

### Wire Myography

Aortas from GPR19 KO mice and WT littermate controls were rapidly excised, cleaned of fat, and cut into 2-mm rings. Rings were placed on a 2-pin myograph (DMT 620M) filled with physiological salt solution (PSS) containing 119 mM NaCl, 4.7 mM KCl, 1.17 mM MgSO_4_, 1.18 mM KH_2_PO_4_, 5.5 mM D-glucose, 25 mM NaHCO_3_, 0.027 mM EDTA, and 2.5 mM CaCl_2_, pH 7.4 when bubbled with 95% O_2_-5% CO_2_ at 37°C. CaCl_2_ was added once PSS pH reached 7.4. After a 30 min equilibration period, aortas were incrementally stretched to 500 mg initial tension. Viability was tested by 60 mM KCl exposure for 5 min. Vessels were washed three times with PSS and allowed to rest for 30 min. A final wash was performed, and vessels rested for an additional 10 min. After the last wash, aortic rings were pre-constricted with a cumulative dose response to prostaglandin F2α (1×10^−7^ to 1×10^−5^ M). After plateau was reached, a cumulative dose response curve to acetylcholine (10^−8^ – 10^−5^ M) or sodium nitroprusside (10^−9^ – 10^−4^ M) was conducted. Ca^2+^-free PSS containing 1 × 10^−6^ sodium nitroprusside was added to determine maximal relaxation. Relaxation percentage was normalized by the change in maximal dilation via Ca^2+^-free PSS. Vessels and data were excluded from the analysis if no constriction to KCl was observed.

### Protein Isolation and Immunoblotting

Heart tissues were rapidly harvested following euthanasia, weighed and flash-frozen in liquid nitrogen. For protein isolation, tissues were minced and lysed in CHAPS buffer (1% CHAPS, 150 mM NaCl, 10 mM HEPES, pH 7.4) using a VWR 4-Place Mini Bead Mill, then incubated on ice for ∼ 2.5 h. Homogenates were spun at 10,000 *g* at 4 °C for 10 min, and the supernatants were collected for immunoblotting. For immunoblotting, protein lysates were quantitated using a BioDrop μLITE Analyzer, prepared in LDS sample buffer, separated using Bolt SDS-PAGE 4–12% or 12% Bis–Tris Plus gels, and transferred to nitrocellulose membranes (all Invitrogen). Membranes were blocked using Intercept (PBS) Blocking Buffer and incubated overnight in the following primary antibodies: rabbit PDK4 (PA5-13776) from ThermoFisher; goat PGC-1α (ab106814), rabbit acetyl K122-SOD2 (ab214675) from Abcam; rabbit GAPDH (2118S), rabbit SOD2 (D3X8F) from Cell Signaling Technologies; rabbit CD36 (18836-1-AP), rabbit CPT1a (15184-1-AP), rabbit CPT1b (22170-1-AP), rabbit HADHA (10758-1-AP), rabbit LCAD (17526-1-AP); HADHA acetyl-lysine (Lys-350/Lys-383/Lys-406) as reported previously (Guo et al., 2016); and GCN5L1 as previously reported (Scott et al., 2012). Protein loading was confirmed using GAPDH as a loading control. Fluorescent anti-goat or anti-rabbit secondary antibodies (red, 700 nm; green, 800 nm) from LiCor were used to detect expression levels. Images were obtained using Licor Odyssey CLx System and protein densitometry was measured using the LiCor Image Studio Lite Ver. 5.2 Software.

### Statistics

Means ± SEM were calculated for all data sets. Data were analyzed using two-way ANOVA with Tukey’s post-hoc testing to determine differences between genotypes and feeding groups. Time course data was analyzed using two-way ANOVA with Sidak’s post-hoc testing. Comparisons between single variable groups were made using unpaired, two-tailed Student’s T-Tests. *P* ≤ 0.05 was considered statistically significant. Statistical analyses were performed using GraphPad Prism 9.5 Software.

## RESULTS

### GPR19 deficiency impedes glucose tolerance in female GPR19 KO mice after a long-term HFD

We previously showed that loss of GPR19 impacted the hepatic response to a short-term high fat diet (HFD; Mushala et al., 2023), but the effect of its deletion on cardiometabolic fitness in response to a long-term metabolic stress remained unclear. We therefore first explored the effects of GPR19 deficiency on metabolism after exposure to a long-term HFD. Long-term HFDs have been extensively characterized as a model that reproduces the early stages of diabetic cardiomyopathy, specifically hyperglycemia, hyperlipidemia, insulin resistance, cardiac metabolic compensation, and a progressive decline in cardiac function (Calligaris et al., 2013, Park et al., 2005, Noyan-Ashraf et al., 2013). Since we previously observed that adropin treatment restores cardiac glucose oxidation in prediabetic obese mice (Thapa et al., 2019), and GPR19 mediates adropin signaling in cardiomyocytes (Thapa et al., 2018), we wanted to investigate whether GPR19 deficiency would exacerbate cardiac metabolic dysfunction under chronic diabetic conditions. Both males and females became obese after 24 weeks of HFD, but male GPR19 KO mice had a non-significant increase in body weight *(P =* 0.09) **(Fig. 2A,E)**. Under chow conditions, the IPGTT demonstrated no GPR19-dependent differences in glucose tolerance in either male **(Fig. 2B)** or female mice **(Fig. 2F)**. However, after long-term high-fat feeding, GPR19 deficiency led to the development of hyperglycemia in only the female mice **(Fig. 2C-D, G-I)**. The opposite sex-dependent phenotype was observed after short-term HFD (Mushala et al., 2023), suggesting that male GPR19 KO mice develop dysfunction faster then plateau, while female GPR19 KO take longer to develop metabolic defects in response to excess dietary fat.

**Figure 2:**
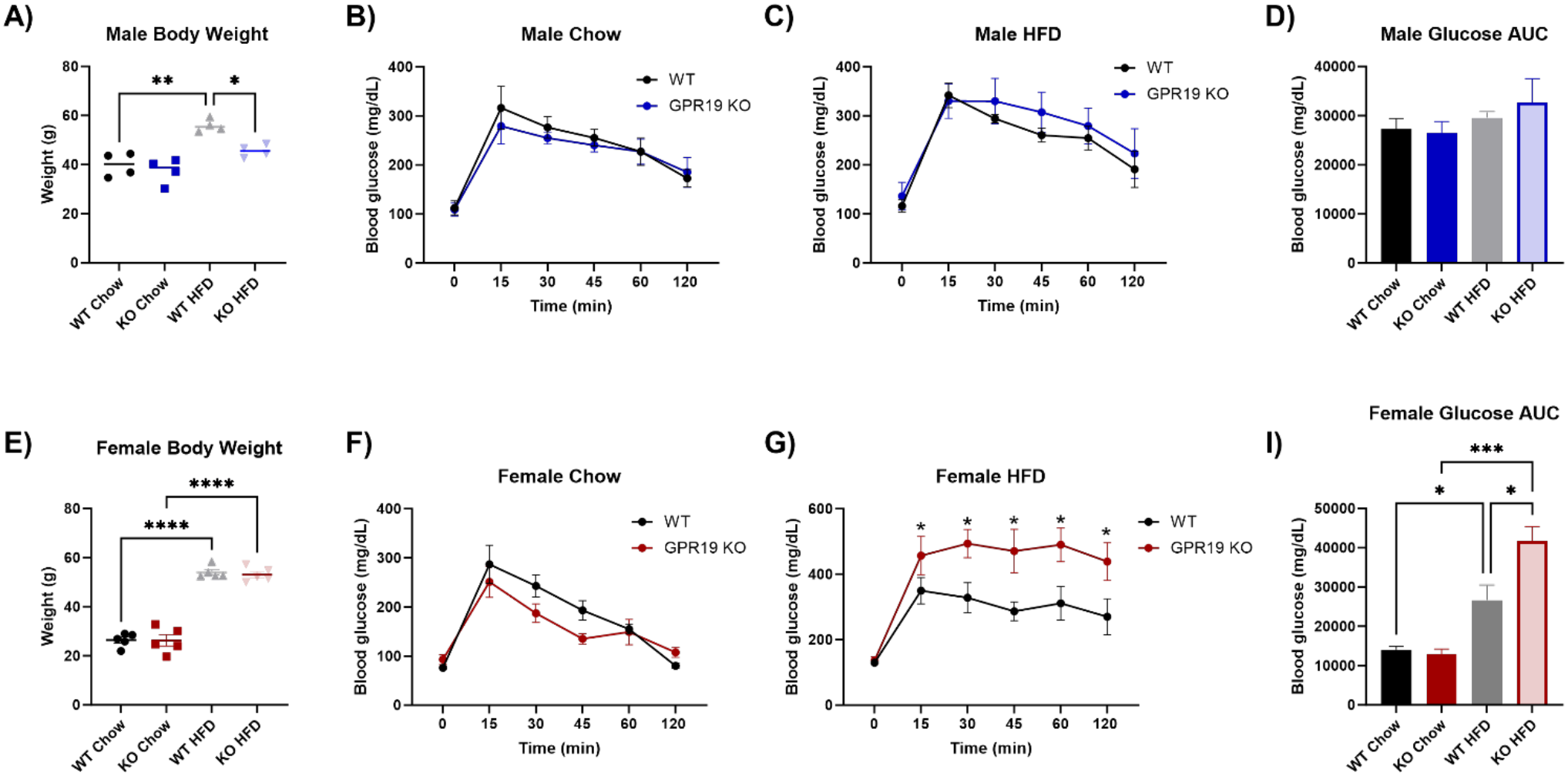
GPR19 deficiency impairs glucose tolerance in female mice after a long-term HFD. Male and female wildtype and GPR19 KO mice were fed either chow or HFD for 24 weeks and subject to an IPGTT. (A–D) Body weight, chow, HFD, and area under the curve (AUC) analysis for male mice. (E–I) Body weight, chow, HFD, and area under the curve (AUC) analysis for female mice. \**P* < 0.05, \*\**P* < 0.01, *** = *P* < 0.001, N = 4-5.

### GPR19 deficiency induces sex-dependent cardiac metabolic dysfunction

Long-term HFD has been shown to impair cardiac energy metabolism by promoting excessive fatty acid utilization that consequently reduces glucose oxidation, in a relationship described as the Randle Cycle (Hue and Taegtmeyer, 2009). The dynamic switch between the use of fatty acids and glucose in the heart contributes to metabolic flexibility, a phenomenon fundamental to optimal cardiac function which, when lost, promotes the development of diabetic cardiomyopathy (DCM). We next determined whether the loss of GPR19 expression after long-term high-fat feeding inhibits cardiac metabolic flexibility. We observed no changes in fatty acid oxidation (FAO) enzyme abundance in the male mice **(Fig. 3A-F).** In contrast, HFD induced a significant decrease in CD36 in female WT mice, and a significant increase in CPT1b and decrease in LCAD abundance in both WT and GPR19 KO female mice, compared to chow controls **(Fig. 3L-O).** Interestingly, there was a GPR19-dependent increase in CPT1b and HADHA, concomitant with a significant decrease in acetylated HADHA (Ac-HADHA; a stimulatory post-translational modification of cardiac FAO enzymes; Alrob et al., 2014; Thapa et al., 2017), suggesting a potential increase in fatty acid utilization in the female mice under diabetic conditions **(Fig.3 N-Q).** Although the loss GPR19 expression did not affect PDK4 abundance in either males **(Fig. 3G)** or females **(Fig. 3R)**, it did lead to a significant increase in GCN5L1 in HFD male mice **(Fig. 3H),** and a significant decrease in chow-fed female mice **(Fig. 3S).** In addition, there were no differences in phos-p44/42 in either sex **(Fig. 3I,T)**, a significant decrease in acetylated SOD2 (Ac-SOD2; an inhibitory post-translational modification, Thapa et al., 2020) and SOD2 in high-fat fed WT and GPR19 KO female mice, with a GPR19-dependent increase in SOD2 under chow conditions **(Fig. 3J-K, U-V)**. Together, these findings suggest that GPR19 deficiency may moderately impair the fatty acid uptake and oxidation machinery in a sex-dependent manner.

**Figure 3:**
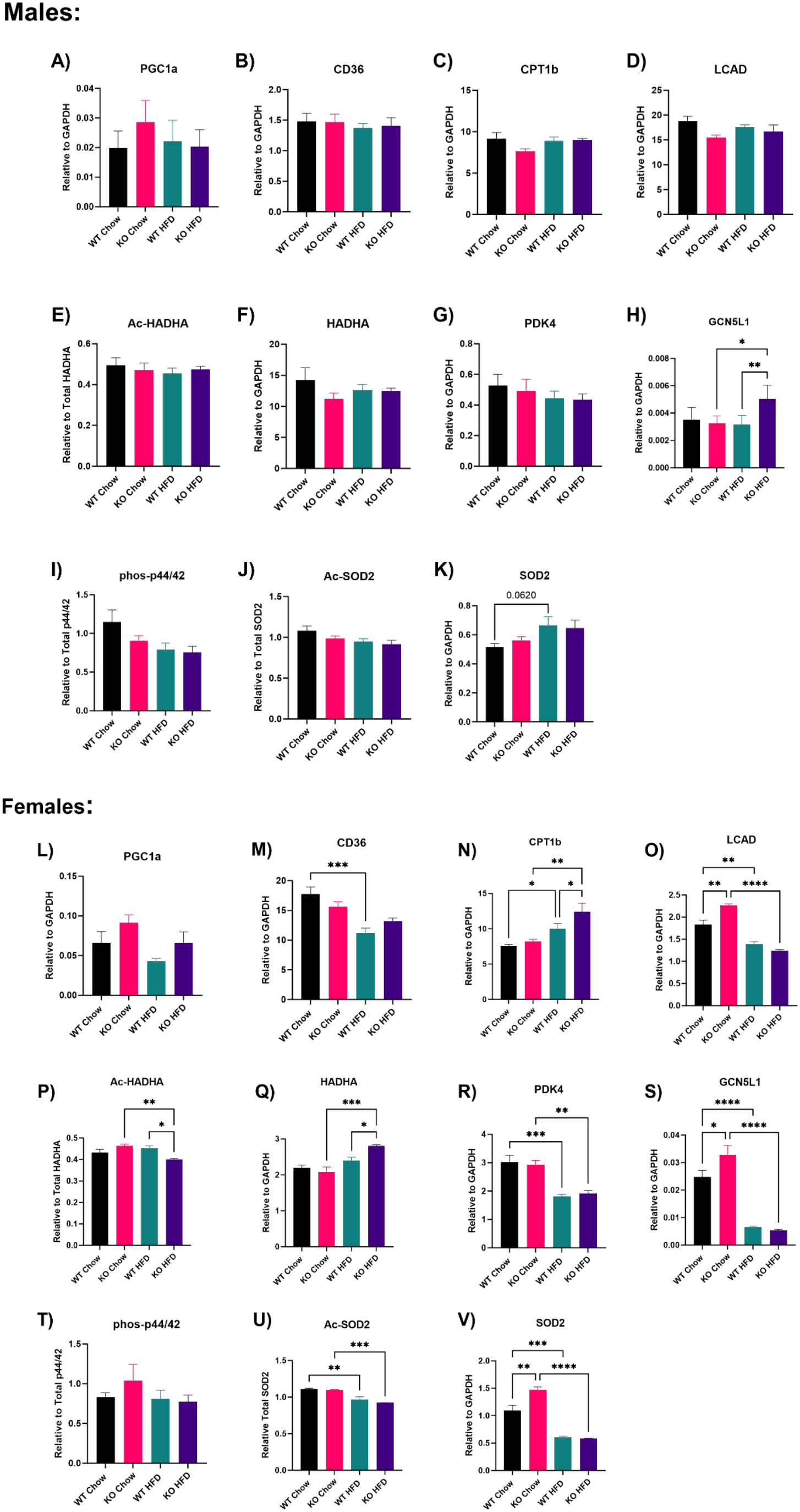
GPR19 deficiency modulates cardiac lipid and glucose metabolic enzymes in female but not male mice after a long-term HFD. After a 24-week HFD, male (A–K) and female (L–V) wildtype or GPR19 KO mice were analyzed for the abundance of cardiac metabolism enzymes. *P < 0.05, **P < 0.01, *** = P < 0.001, N = 4-5.

### The loss of GPR19 expression does not affect cardiac fuel substrate use, but impairs functional parameters *in vivo* and *ex vivo*

Numerous studies have shown that sustained cardiac metabolic dysregulation contributes contractile dysfunction in the heart (Karwi et al., 2018). Since we demonstrated that GPR19 deficiency may modulate the cardiac fuel metabolism phenotype under diabetic conditions, we wanted to explore whether this led to altered rates of substrate use and cardiac function. To investigate this, we used an *ex vivo* technique that not only incorporates radiolabeled substrates to trace fatty acid oxidation and glucose oxidation but simultaneously assesses cardiac function. Under chow conditions, there was a moderate downward trend in FAO in male GPR19 KO mice *(P* = 0.11), with no changes in glucose oxidation or cardiac function compared to WT controls **(Fig. 4A-F)**. Similarly, the loss of GPR19 expression in chow-fed female mice did not exhibit any GPR19-dependent changes in cardiac substrate metabolism or function **(Fig. 4G-L).**

**Figure 4:**
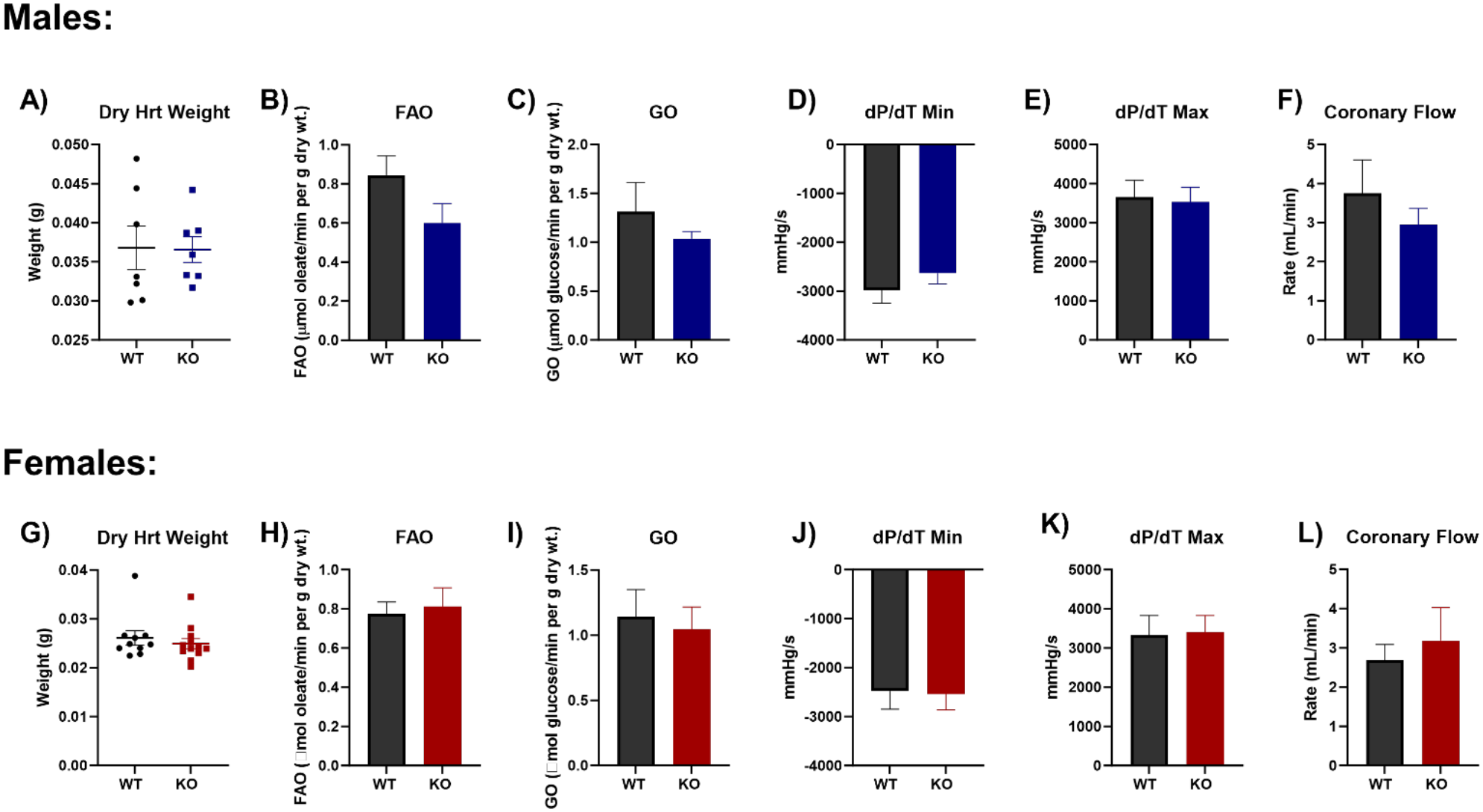
GPR19 deficiency does not affect cardiac substrate use or function under basal conditions *ex vivo*. Male and female wildtype and GPR19 KO mice were fed a chow diet and subject to *ex vivo* working heart analysis to analyze the following parameters: (A, G) dry heart weight, (B-C, H-I) metabolic rates of substrate utilization i.e. fatty acid and glucose oxidation, (D-E, J-K) LV contractility and (F, L) coronary flow. N = 4-10.

After high-fat feeding, there was a significant decrease in coronary flow and cardiac output in the absence of substrate-specific metabolic changes in the male GPR19 KO mice compared to WT controls **(Fig. 5A-G).** In contrast, female GPR19 KO mice exhibited non-significant increases in dry heart weight, cardiac output and coronary flow, with no changes in fatty acid oxidation and glucose oxidation, compared to WT controls after high-fat feeding **(Fig. 5H-N).**

**Figure 5:**
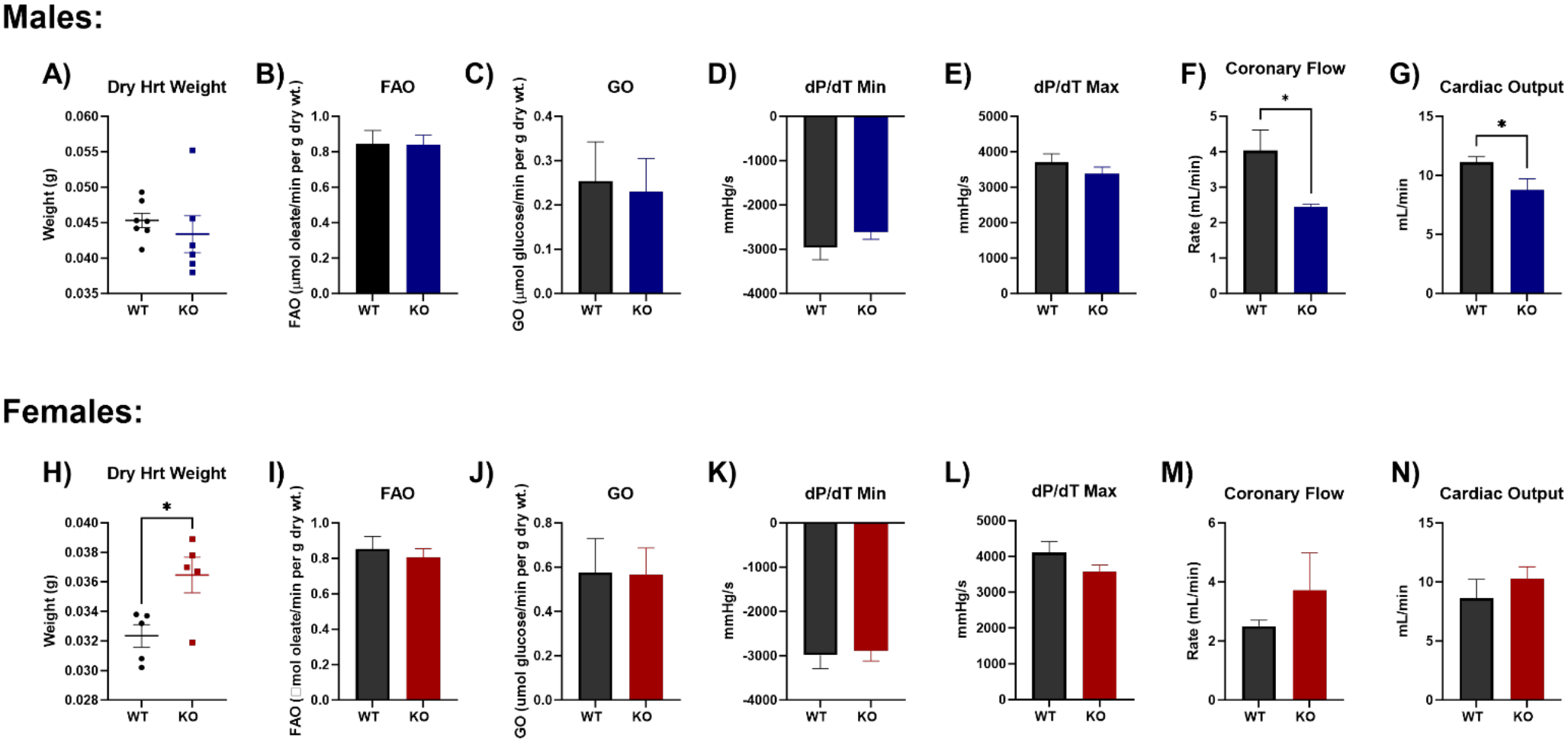
The loss of GPR19 under diabetic conditions does not alter substrate oxidation rates but inhibits cardiac functional parameters in a sex-dependent manner *ex vivo.* After long-term HFD, male and female wildtype and GPR19 KO mice were subject to *ex vivo* working heart analysis to analyze the following parameters: (A, H) dry heart weight, (B-C, I-J) metabolic rates of substrate utilization, i.e. fatty acid and glucose oxidation, (D-E, K-L) LV contractility and (F-G, M-N) coronary flow and cardiac output. \**P* < 0.05, N = 4-10.

Due to the GPR19-dependent changes in functional parameters in the male mice, specifically coronary flow, we wanted to determine if this was due to alterations in vasoreactivity. Surprisingly, GPR19 deficiency did not induce endothelial or smooth muscle dysfunction in male mice on chow or HFD **(Fig. 6)**, indicating that the changes observed in coronary flow *ex vivo* are not due to impaired vascular tone but rather other unidentified myocardial impediments.

**Figure 6:**
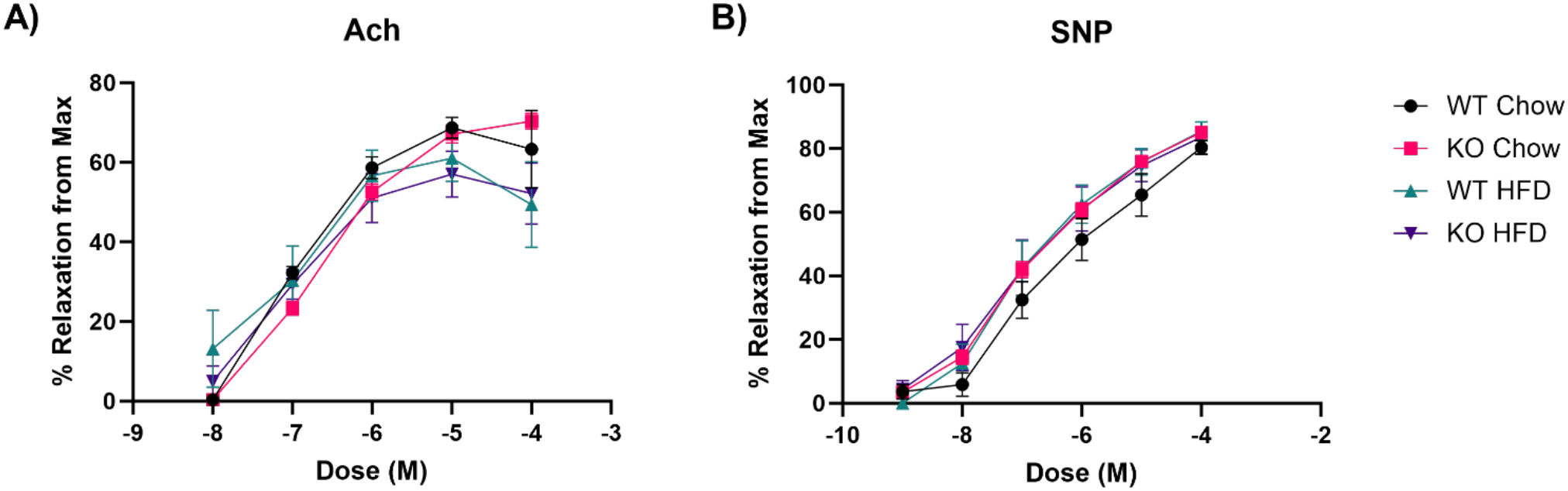
GPR19 deficiency does not affect vascular reactivity. Male wildtype and GPR19 KO mice on either chow or long-term HFD were subject to wire myography experiments to analyze aortic and vascular smooth muscle cell isometric contractility in response to (A) acetylcholine (Ach) and (B) sodium nitroprusside (SNP), respectively. N = 4-6.

Echocardiographic evaluation showed non-significant increases in LVEF (*P* = 0.09) and IVCT *(P =* 0.10) in male GPR19 KO mice compared to wildtype controls under chow-fed conditions, suggesting the development of systolic dysfunction **(Table 1).** There were moderate increases in IVRT *(P =* 0.06), IVCT (*P* = 0.17), LV MPI (*P* = 0.15) and a modest decrease in stroke volume (*P* = 0.08) in chow fed female GPR19 KO mice compared to WT controls **(Table 2).** Interestingly, there was a non-significant GPR19-dependent increase in left ventricular volume (*P* = 0.09) and diameter (*P* = 0.10) during diastole in the female mice on an HFD. While high-fat feeding induced diastolic dysfunction in both male **(Table 1)** and female **(Table 2)** mice as evidenced by an increase in MV E/e’, the loss of GPR19 expression modestly (but non-significantly) exacerbated this phenotype in both sexes. Overall, this data indicates that GPR19 deficiency does not affect substrate utilization *ex vivo but* induces a gradual decline in cardiac contractile function and hemodynamics under diabetic conditions *in vivo*.

**Table 1:** Echocardiography of male mice after chow and long-term HFD Key: # - significant relative to KO Chow, $ - significant relative to WT HFD

| **Parameter** | **WT Chow** | **KO Chow** | **WT HFD** | **KO HFD** |
|---|---|---|---|---|
| Heart Rate (BPM) | 416 ± 19.42 | 378.5 ± 14.62 | 468 ± 20.3 | 452.4 ± 11.28<sup>#</sup> |
| Volume (s; µL) | 52.84 ± 2.96 | 38.94 ± 3.91 | 43.89 ± 3.61 | 41.03 ± 3.27 |
| Volume (d; µL) | 105.7 ± 5.80 | 91.02 ± 5.66 | 101.4 ± 7.67 | 88.06 ± 6.68 |
| Diameter (s; mm) | 3.55 ± 0.08 | 3.12 ± 0.13 | 3.28 ± 0.14 | 3.19 ± 0.11 |
| Diameter (d; mm) | 4.76 ± 0.11 | 4.46 ± 0.12 | 4.66 ± 0.16 | 4.39 ± 0.15 |
| LV Mass (mg) | 190.4 ± 19.76 | 178.1 ± 13.79 | 189.3 ± 16.97 | 188 ± 15.07 |
| LV AW (s; mm) | 1.33 ± 0.04 | 1.42 ± 0.07 | 1.48 ± 0.05 | 1.45 ± 0.06 |
| LV AW (d; mm) | 0.956 ± 0.04 | 0.973 ± 0.03 | 0.969 ± 0.05 | 1.09 ± 0.04 |
| LV PW (s; mm) | 1.16 ± 0.10 | 1.31 ± 0.10 | 1.28 ± 0.10 | 1.20 ± 0.04 |
| LV PW (d; mm) | 0.874 ± 0.08 | 0.922 ± 0.08 | 0.909 ± 0.08 | 0.915 ± 0.04 |
| Cardiac Output (mL/min) | 21.8 ± 0.89 | 19.7 ± 1.95 | 27.0 ± 3.13 | 21.2 ± 1.65 |
| Stroke Volume (µL) | 52.8 ± 3.10 | 52.1 ± 4.32 | 57.5 ± 5.60 | 47.0 ± 3.66 |
| Ejection Fraction (%) | 50.0 ± 0.89 | 57.2 ± 3.12 | 56.4 ± 2.41 | 53.4 ± 1.08 |
| Fractional Shortening (%) | 25.4 ± 0.56 | 30.1 ± 2.19 | 29.6 ± 1.65 | 27.4 ± 0.69 |
| MV E (mm/s) | 632 ± 22.4 | 651 ± 19.5 | 595 ± 14.0 | 705 ± 31.0<sup>\$</sup> |
| MV A (mm/s) | 370 ± 43.0 | 351 ± 20.9 | 383 ± 20.7 | 464 ± 23.4 |
| E/A | 1.82 ± 0.20 | 1.89 ± 0.12 | 1.57 ± 0.07 | 1.54 ± 0.10 |
| e’ (mm/s) | 23.1 ± 2.04 | 25.3 ± 2.28 | 19.7 ± 1.13 | 21.7 ± 1.77 |
| E/e’ | 28.1 ± 1.72 | 26.8 ± 2.46 | 30.8 ± 2.00 | 33.3 ± 2.20 |
| IVCT | 14.0 ± 0.96 | 17.3 ± 0.71 | 15.0 ± 0.66 | 15.9 ± 1.45 |
| IVRT | 16.1 ± 0.54 | 15.4 ± 1.20 | 14.2 ± 0.71 | 14.0 ± 0.46 |
| Left Atrial Area (mm<sup>2</sup>) | 4.59 ± 0.21 | 4.90 ± 0.34 | 4.79 ± 0.23 | 5.62 ± 0.28 |

**Table 2:** Echocardiography of female mice after chow and long-term HFD Key: * - significant relative to WT Chow, # - significant relative to KO Chow, $ - significant relative to WT HFD

| **Parameter** | **WT Chow** | **KO Chow** | **WT HFD** | **KO HFD** |
|---|---|---|---|---|
| Heart Rate (BPM) | 435 ± 8.35 | 428 ± 16.7 | 468 ± 16.4 | 420 ± 18.8 |
| Volume (s; µL) | 32.1 ± 5.09 | 31.1 ± 3.01 | 34.1 ± 2.38 | 44.9 ± 0.79 |
| Volume (d; µL) | 77.9 ± 6.14 | 70.2 ± 3.57 | 75.2 ± 3.25 | 91.8 ± 1.73<sup>#</sup> |
| Diameter (s; mm) | 2.86 ± 0.18 | 2.85 ± 0.12 | 2.96 ± 0.08 | 3.32 ± 0.03 |
| Diameter (d; mm) | 4.17 ± 0.14 | 4.00 ± 0.09 | 4.12 ± 0.07 | 4.48 ± 0.04<sup>#</sup> |
| LV Mass (mg) | 118 ± 11.4 | 120 ± 8.73 | 136 ± 6.42 | 155 ± 10.1 |
| LV AW (s; mm) | 1.22 ± 0.03 | 1.34 ± 0.09 | 1.29 ± 0.08 | 1.23 ± 0.05 |
| LV AW (d; mm) | 0.890 ± 0.06 | 0.947 ± 0.08 | 0.931 ± 0.04 | 0.855 ± 0.03 |
| LV PW (s; mm) | 0.969 ± 0.09 | 0.925 ± 0.02 | 1.06 ± 0.05 | 1.17 ± 0.08 |
| LV PW (d; mm) | 0.627 ± 0.05 | 0.672 ± 0.02 | 0.792 ± 0.04 | 0.847 ± 0.07 |
| Cardiac Output (mL/min) | 19.9 ± 0.67 | 16.7 ± 1.00 | 19.2 ± 0.97 | 19.6 ± 1.01 |
| Stroke Volume (µL) | 45.8 ± 1.64 | 39.0 ± 1.86 | 41.1 ± 1.54 | 46.8 ± 1.46<sup>#</sup> |
| Ejection Fraction (%) | 59.7 ± 3.04 | 55.9 ± 2.79 | 54.7 ± 1.60 | 51.0 ± 0.83 |
| Fractional Shortening (%) | 31.6 ± 1.95 | 28.9 ± 1.80 | 28.1 ± 1.02 | 25.9 ± 0.53 |
| MV E (mm/s) | 776 ± 37.4 | 634 ± 22.3 | 629 ± 39.8* | 698 ± 29.0 |
| MV A (mm/s) | 363 ± 60.4 | 352 ± 37.3 | 354 ± 32.9 | 377 ± 25.9 |
| E/A | 2.33 ± 0.33 | 1.91 ± 0.25 | 1.80 ± 0.09 | 1.88 ± 0.15 |
| e’ (mm/s) | 30.2 ± 1.88 | 25.2 ± 2.02 | 18.6 ± 1.63* | 20.1 ± 1.84 |
| E/e’ | 25.8 ± 0.67 | 25.6 ± 1.30 | 34.3 ± 2.34* | 35.4 ± 2.10<sup>#</sup> |
| IVCT | 13.1 ± 0.72 | 16.6 ± 1.52 | 13.7 ± 0.48 | 15.5 ± 1.26 |
| IVRT | 11.6 ± 1.08 | 14.9 ± 1.07 | 13.6 ± 0.34 | 14.7 ± 0.58 |
| Left Atrial Area (mm<sup>2</sup>) | 4.88 ± 0.20 | 4.12 ± 0.24 | 4.97 ± 0.30 | 5.17 ± 0.47 |

## DISCUSSION

In this study, we demonstrate the role of the orphan G-protein coupled receptor, GPR19, in the regulation of systemic and cardiac-specific metabolic homeostasis in diet-induced obesity. Using a whole-body *Gpr19^-/-^* mouse model, we show that GPR19 deficiency induces a shift in whole-body energy metabolism by decreasing glucose disposal in a sex-dependent manner. Assessment of systemic metabolic performance suggests that GPR19 deficiency may be associated with an increased fat mass and decreased physical activity, particularly in female mice (Mushala et al., 2023). Diet-induced obese female GPR19 KO mice show decreased whole-body glucose tolerance, combined with altered expression of key cardiac lipid metabolism enzymes and moderate cardiac dysfunction. Together, these findings reveal a potential role for GPR19 in modulating nutrient signaling and substrate oxidation preferences in the heart. Furthermore, the data presented in this report provide further evidence that GPR19 may mediate adropin signaling *in vivo* under obese conditions. To date, only <60 primary research articles on the GPR19 receptor are cited in the PubMed database, with a significant focus on its role in central physiology (O’Dowd et al., 1999, Stein et al., 2016, Hossain et al., 2016, Stubbs et al., 2023). Since its initial discovery in the brain (O’Dowd et al., 1999), subsequent studies identified GPR19 as a circadian oscillating GPCR that alters locomotor activity rhythm (Yamaguchi et al., 2021), and which regulates dipsogenic behavior in rodents (Stein et al., 2016).

Numerous animal studies have confirmed the long-established phenomenon that estrogen exerts a protective effect on the heart, decreasing the incidence of cardiometabolic disease in females compared to males, but that this is lost post-menopause (Norheim et al., 2019, Clegg et al., 2017). Fleigner *et al*. (2010) identified sexual dimorphic expression patterns in mouse hearts, where the females exhibited a higher expression of mitochondrial metabolism genes and fibrosis genes, thus slowing the progression of heart failure. We observed GPR19-dependent changes in the cardiac fatty acid metabolism protein machinery in both male and female mice **(Fig. 3)** that was similarly based on the dietary period. The absence of differences in GPR19 mRNA expression (data not shown) may further suggest sexual dimorphic responses to the duration of high-fat feeding. While the effects of GPR19 deficiency on cardiac lipid metabolism did not translate to impaired FAO *ex vivo*, we observed gradual functional decline *in vivo* and *ex vivo* after a long-term HFD **(Fig. 4-5**, **Table 1-2).** Together, GPR19 KO mice exhibited cardiometabolic dysfunction as evidenced by hyperglycemia **(Fig. 2)** and moderate increases in diastolic dysfunction **(Table 1-2)**; key features of early-stage DCM. These findings suggest that GPR19 expression in the heart is important for metabolic homeostasis and thus a potential therapeutic target for obesity-related cardiac dysfunction. Further studies need to be conducted to investigate whether the effects of GPR19 on systemic and cardiac-specific metabolism are due to intrinsic sexual dimorphism or other sex-specific features.

Previous studies have shown that adropin, a liver-and-brain derived peptide hormone, acts as a ligand for GPR19 in several cell types including the heart (Thapa et al., 2018, Gao et al., 2019, Rao and Herr 2017), however there has been no robust evidence of a potential interaction *in vivo.* Interestingly, the GPR19 KO mice characterized in this report exhibit a similar phenotype to adropin (*Enho*) KO mice under obese conditions (Kumar et al., 2008, Kumar et al., 2012). Furthermore, transgenic adropin overexpression in mice had an opposite phenotype, showing an improvement in these metabolic parameters (Kumar et al., 2008), which further suggests that GPR19 expression may mediate adropin signaling *in vivo*.

Bresnick *et al*. (2003) proposed that GPR19 signals through Gαi, which was later confirmed by Rao and Herr via *in vitro* signaling studies (Rao and Herr 2017). The authors demonstrated a dose-dependent decrease in cAMP production due to adropin-mediated GPR19 activation which was further validated using a TGFa-shedding assay (Rao and Herr 2017). A few studies report that GPR19 exhibits constitutive activity, however there was extreme variability in response to cAMP dependent signaling (Bresnick *et al*., 2003; Martin *et al*., 2015). Further characterization through pharmacological assays is required to establish basal GPR19 receptor activity and confirm adropin as its cognate ligand. Structure-activity relationship studies need to be conducted to identify the adropin-GPR19 binding interface and other pharmacodynamic properties.

Previous studies have shown that adropin expression is regulated by the biological clock, exhibiting rhythmicity driven by several potential upstream transcription factor binding sites including Bmal1 (Ghoshal et al., 2018). Notably, GPR19 deficiency has been reported to downregulate Bmal1 expression (Yamaguchi et al., 2021), the master clock gene that interacts with RORα/γ nuclear receptors to modulate lipid and carbohydrate metabolism (Peek et al., 2013, Liu et al., 2007, Jacobi et al., 2015). This intriguing observation raises the possibility that circadian regulation could serve as a plausible link between adropin-GPR19 signaling and its effects on cardiac energy metabolism *in vivo*.

In conclusion, this chapter provides robust evidence that GPR19 serves as a potential regulator of whole-body and cardiac-specific metabolic homeostasis in diet-induced obesity. Therefore, we propose this orphan GPCR as a potential target for therapeutic applications in obesity-induced cardiac dysfunction such as DCM.

## FUNDING

This work was supported by: National Institute of Health Fellowships (F31DK134089 and T32HL110849) to B.A.S.M, and National Institute of Health Research Grants (R01HL147861, R0HL156874) and American Heart Association Established Investigator Award (23EIA1037834) to I.S. Echocardiography was carried out by the University of Pittsburgh Vascular Medicine Institute Small Animal Ultrasonography Core, which received funding from the NIH Shared Instrumentation Grant Program (S10OD023684).

## AUTHOR CONTRIBUTIONS

B.A.S.M., M.W.S., J.R.M., N.B., M.S-S., P.B., S.H., and A.V. executed experiments. A.S. and M.J.J. provided critical expertise manuscript. B.A.S.M. wrote the manuscript. I.S. planned experiments, performed secondary analysis of data, and edited the manuscript. B.A.S.M. wrote the manuscript. All authors have reviewed the final manuscript and agree with the submission.

## COMPETING INTERESTS

The authors declare that they have no competing financial or advisory/consulting interests related to the submission and publication of this article.

## MATERIALS AND CORRESPONDENCE

Requests for materials, along with any correspondence related to this article, should be addressed to Iain Scott, PhD.

## Notes

### Competing Interest Statement

The authors have declared no competing interest.

